# G-quadruplex-forming potential at repetitive and recombination-associated loci in *Leishmania*

**DOI:** 10.64898/2026.12.17.774740

**Authors:** Jing Hong, Takaya Sakura, Kiyoshi Kita, Daniel Ken Inaoka, Hirotaka Matsumoto

## Abstract

Repetitive DNA contributes to the genomic plasticity of *Leishmania*, but the sequence features shaping its evolution remain poorly understood. Here, we integrated sequence prediction, published G4-seq and replication protein A subunit 1 (RPA1) ChIP-seq profiles, and thioflavin T assays to investigate G-quadruplex (G4)-forming potential at repetitive loci. Predicted G4-forming sequences (PQSs) were more abundant in intergenic regions than in protein-coding gene regions, and PQS and G4-seq analyses highlighted G4-forming potential at selected tandem gene arrays, intragenic repeats, and homologous repeats associated with DNA amplification. Thioflavin T assays supported the folding potential of selected sequences, while RPA1 signals showed local enrichment near intergenic PQSs. These findings support a reciprocal model in which G4 formation may influence recombination and repeat turnover, while duplication and sequence exchange reshape the distribution of G4-forming sequences. The identified loci provide a foundation for testing this interplay between DNA secondary structure and repeat evolution, offering a new perspective on the genomic plasticity of *Leishmania*.

## Introduction

*Leishmania* parasites cause cutaneous, mucocutaneous, and visceral leishmaniasis (1) and provide a distinctive system for studying how genome architecture shapes gene expression and adaptation (2). Many protein-coding genes are organized into polycistronic transcription units, making RNA processing, mRNA stability, and translation central to gene-specific regulation (3). Changes in gene and chromosome copy numbers can alter transcript abundance via gene-dosage effects (4). Tandem gene arrays (TGAs) are a prominent component of this architecture, and approximately 200 arrays have been identified in the *Leishmania major* genome, with substantial copy-number variation among species and strains (5).

Repetitive sequences provide substrates for several processes that affect genome organization. Gene conversion transfers sequence information between homologous copies and can homogenize paralogs or generate mosaic sequences. Unequal exchange and other recombination pathways can alter repeat copy numbers, whereas recombination involving direct or inverted repeats can generate circular or linear extrachromosomal amplicons, respectively (6,7). Studies on *Leishmania* gene families have documented the concerted evolution of *β*-tubulin genes (8), extensive gene conversion within the SCGR/SCA cluster (9), and recombination-associated diversification of GP63 and *δ*-amastin families (10,11). These examples illustrate related but distinct outcomes of homology-mediated sequence exchange.

Repeat evolution also occurs within individual genes. *Leishmania* proteins can contain extensive tandem repeat (TR) segments, including repeats in parasite antigens (12). Our previous comparison of protozoan proteomes identified distinctive low-complexity repeat architectures in *Leishmania* and *Trypanosoma* and suggested that sequence homogenization may contribute to their maintenance (13). Intragenic repeat arrays and tandem duplicated genes differ in scale, function, and selection constraints; however, both contain repeated homologous segments. Replication slippage, unequal exchange, and gene conversion can affect these segments differently (14,15). Identifying local sequence features shared across these architectures may therefore help explain where repeat turnover occurs.

G-quadruplexes (G4s) are candidate structural features relevant to this question. These noncanonical nucleic acid structures form through the stacking of guanine tetrads and can influence replication, transcription, and genome stability (16). DNA G4 formation can impede replication and alter the substrates available to repair pathways, thus providing a potential connection between guanine-rich sequences and repeat instability (15). There is experimental support from several model systems. In budding yeast, instability of the G4-forming CEB1 minisatellite depends on Pif1 helicase activity, intact G4-forming motifs, and replication orientation (17,18). In mammalian cells lacking the BLM helicase, sister-chromatid exchanges are enriched near G4 motifs in transcribed genes (19).

G4-associated sequence exchange has also been examined at variable surface-antigen loci of pathogens. A G4-forming element near *pilE* is required for pilin antigenic variation in *Neisseria gonorrhoeae* (20), and the corresponding G4 interacts with *Escherichia coli* RecA and stimulates strand exchange *in vitro* (21). In *Plasmodium falciparum*, recombination events involving virulence genes are spatially associated with G4-forming motifs (22). These studies have connected G4-forming sequences with recombination through different forms of evidence, ranging from genetic perturbations to breakpoint associations. They motivated the investigation of analogous relationships in *Leishmania*, whose repeat architectures and recombination pathways require evaluation in their own biological context.

The relatively GC-rich genomes of *Leishmania* (23) contain numerous putative G4-forming sequences (PQSs) (24). In *L. major*, G4-seq mapped sites of polymerase stalling under G4-promoting conditions *in vitro* (25). G4s may regulate transcription in trypanosomatids, although their roles in *Leishmania* remain unclear (26). PQS distributions vary among trypanosomatids, and chromatin mapping in *Trypanosoma brucei* revealed DNA G4 enrichment in coding regions and at transcription start sites (27).

In *L. major*, R-loop distributions correlate with G4-associated features, and loss of RNase H1 alters replication timing and genome stability (28). Replication initiation and replication stress responses have also been linked to local sequence features and polycistronic genome organization (29,30). By exposing G-rich DNA, R-loops may link transcription to G4 formation (31). Intergenic regions include untranslated regions (UTRs) and RNA-processing sites. In *L. donovani*, predicted RNA G4 motifs are particularly enriched in 3*′* UTRs (32). How intergenic DNA PQSs relate to local repeat architecture remains unclear.

Here, we investigated how G4-forming potential relates to three classes of repetitive regions in *Leishmania*: intergenic spacers of selected TGAs, coding regions containing extensive intragenic TRs, and homologous direct or inverted repeats associated with extrachromosomal DNA amplification. We combined comparative PQS analysis with published *in vitro* G4-seq profiles to examine G4-forming potential across these repeat architectures. Thioflavin T (ThT) assays of selected oligonucleotides, including sequences from these amplification-associated repeats, were used to assess G4-forming potential *in vitro*. We also analyzed RPA1 ChIP-seq profiles (30) around intergenic PQSs to evaluate these sequence-based and biochemical observations in a cellular context. This approach distinguishes G4-forming potential from associations with an ssDNA-binding factor and identifies candidate loci for investigating how DNA structure and repetitive sequence evolution may influence one another.

## Results

### PQSs are enriched in intergenic regions of *Leishmania* genomes

We examined the distribution of PQSs in reference genomes of *Leishmania* and related kinetoplastids (Table S1) by calculating their densities in protein-coding gene and intergenic spacer (IGS) regions (Figure 1a). In all six *Leishmania* species examined, PQS density was approximately fivefold higher in IGS regions than in protein-coding regions. The corresponding intergenic-to-coding density ratios in the comparator species ranged from approximately 0.5 to 2.4. In comparisons between *Leishmania* and the other kinetoplastids examined, the ratios of *Leishmania* PQS density to comparator-species PQS density ranged from 0.5 to 2.1 in protein-coding regions and from 2.8 to 7.4 in IGS regions. Together, these comparisons demonstrate that PQS enrichment in *Leishmania* IGS regions is evident both relative to protein-coding regions within the same genomes and relative to the IGS regions of comparator species.

**Figure 1:**
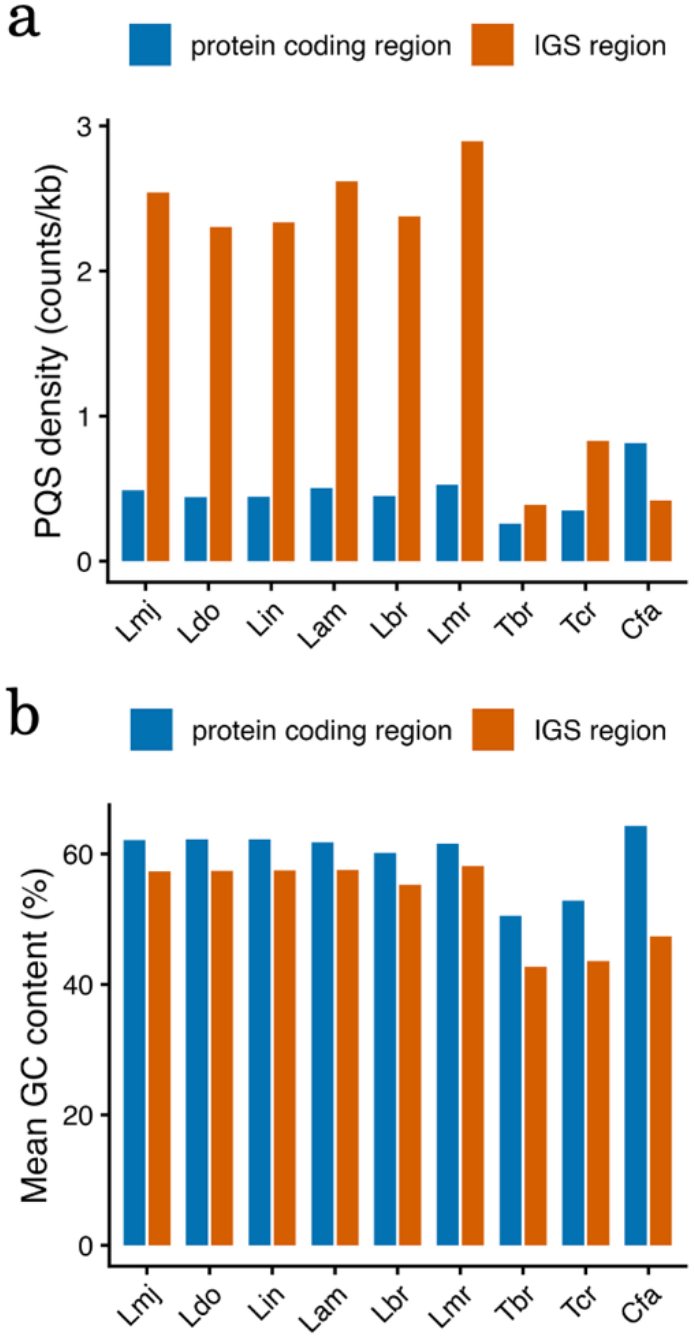
Predicted G-quadruplex-forming sequence (PQS) density and GC content in coding and intergenic regions. (a) Densities of PQSs (counts per kb) and (b) mean GC content in protein-coding regions (blue) and intergenic spacer (IGS) regions (orange) across six Leishmania species and three other kinetoplastids. Species abbreviations are as follows: Lmj, *L. major; Ldo, L. donovani*; *Lin, L. infantum; Lam, L. amazonensis; Lbr, L. braziliensis; Lmr, L. martiniquensis; Tbr, T. brucei; Tcr, T. cruzi; and Cfa, C. fasciculata*.

To explore the relationship between PQS enrichment and nucleotide composition, we compared the GC content between protein-coding gene and IGS regions (Figure 1b). The GC content was higher in protein-coding gene regions than in IGS regions across the species examined, including all six *Leishmania* species. Notably, *Crithidia fasciculata* exhibited a higher GC content in protein-coding gene regions than did the *Leishmania* species, whereas the IGS GC content was higher in *Leishmania* than in the comparator species. Therefore, the relatively high GC content of *Leishmania* IGSs may have contributed to their elevated PQS density in the interspecific comparisons. However, the preferential enrichment of PQSs in *Leishmania* IGSs, despite their lower GC content relative to the protein-coding gene regions, suggests that the average GC content alone is unlikely to fully explain the contrasting PQS densities between these genomic compartments.

### G4-forming potential at representative repetitive loci

Having characterized the genome-wide distribution of PQSs, we next examined their organization at representative repetitive loci to explore the possible relationship between G4-forming potential and repeat architecture. We considered two distinct genomic contexts: IGSs between tandemly arranged genes and TRs within protein-coding regions. At representative loci, we compared the locations of PQSs with previously published *in vitro* G4-seq profiles (25) (Figure 2).

**Figure 2:**
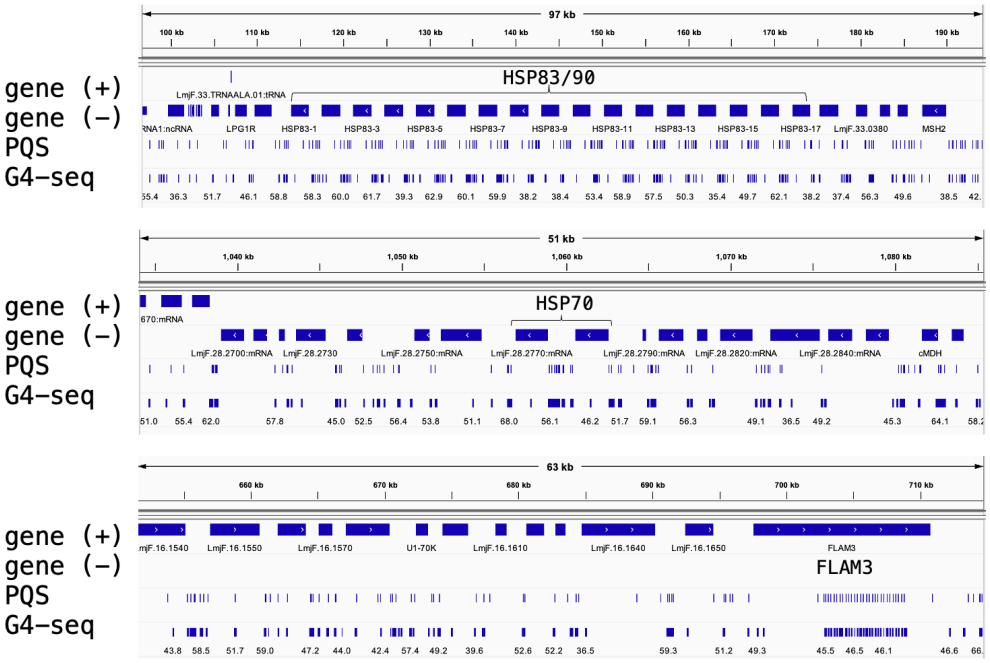
Predicted G-quadruplex-forming sequences (PQSs) and G4-seq peak intervals at representative repetitive loci. Panels from top to bottom show the Hsp83/Hsp90 tandem array, the region containing two adjacent Hsp70 gene models represented in the reference assembly, and the region encompassing Flam3 in *L. major*. Tracks show gene annotations on the positive and negative strands, PQSs, and G4-seq peak intervals.

In the Hsp83/Hsp90 tandem array, numerous PQSs and G4-seq signals were observed in IGSs between successive gene copies. Both features were also observed in the interval between the two adjacent Hsp70 gene models. At the Flam3 locus, numerous PQSs and G4-seq signals were instead observed within the repeat-containing protein-coding region. These examples illustrate the G4-forming potential of distinct repetitive contexts, encompassing both IGSs within tandem gene loci and intragenic repeat-containing regions.

To complement these observations, we assessed ten PQS-containing sequences using an *in vitro* ThT fluorescence assay (33) (Figure 3). Almost all sequences produced fluorescence responses consistent with G4-forming potential relative to the negative controls, providing additional biochemical support for the folding potential of the selected sequences under the assay conditions.

**Figure 3:**
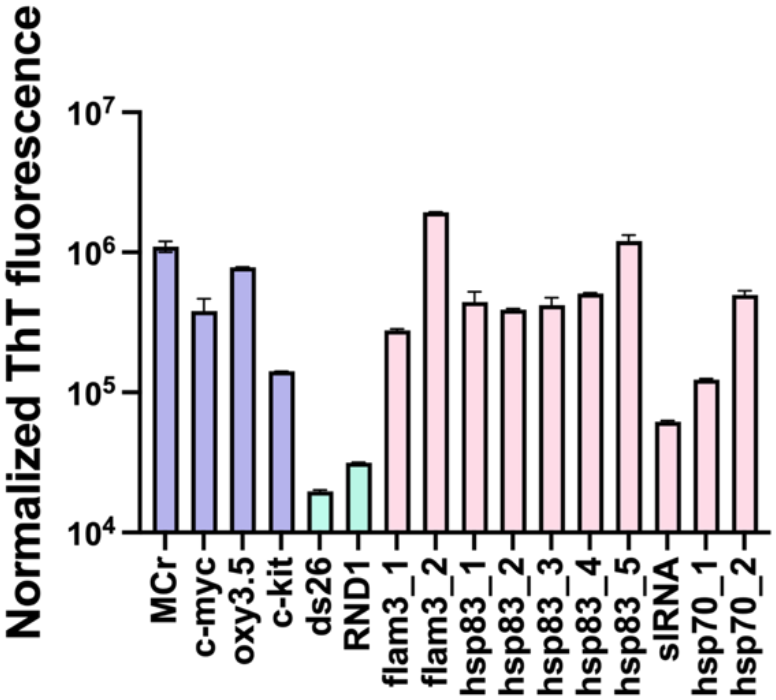
Thioflavin T (ThT) fluorescence responses of selected predicted G-quadruplex-forming sequences (PQSs). The four purple bars represent previously reported G4-forming sequences used as positive controls, and the two green bars represent negative controls. Pink bars represent two Flam3 sequences, five Hsp83/Hsp90-associated IGS sequences, one sequence between spliced-leader RNA genes, and two Hsp70-associated IGS sequences, in the indicated order. ThT fluorescence intensity (a.u.) is shown on a logarithmic axis. The assay provides supporting evidence for folding potential under the experimental conditions. Oligonucleotide sequences are listed in Table S2.

### Selected tandem gene loci show high intergenic PQS and G4-seq coverage

Next, we examined nine loci containing tandemly arranged homologous genes with published associations with gene duplication, sequence homogenization, recombination, or copy-number variation: Scgr/Sca (9), an adenylate cyclase-associated locus (34), Gp63 (10), Psa2/Gp46 (35), *α*-tubulin (36), *β*-tubulin (8), Hsp70 (37,38), Hsp83/Hsp90 (5,39), and amastin/tuzin (11,40). Supporting evidence differs among loci, encompassing both studies of concerted evolution or recombination and studies principally documenting duplication or copy-number variation (Table S3).

For each selected locus, we calculated the unweighted mean PQS and G4-seq peak coverage across eligible constituent IGSs (Figure 4). We then ranked the nine locus-level means together with the individual background IGS coverage values to describe their relative positions (see Materials and Methods).

**Figure 4:**
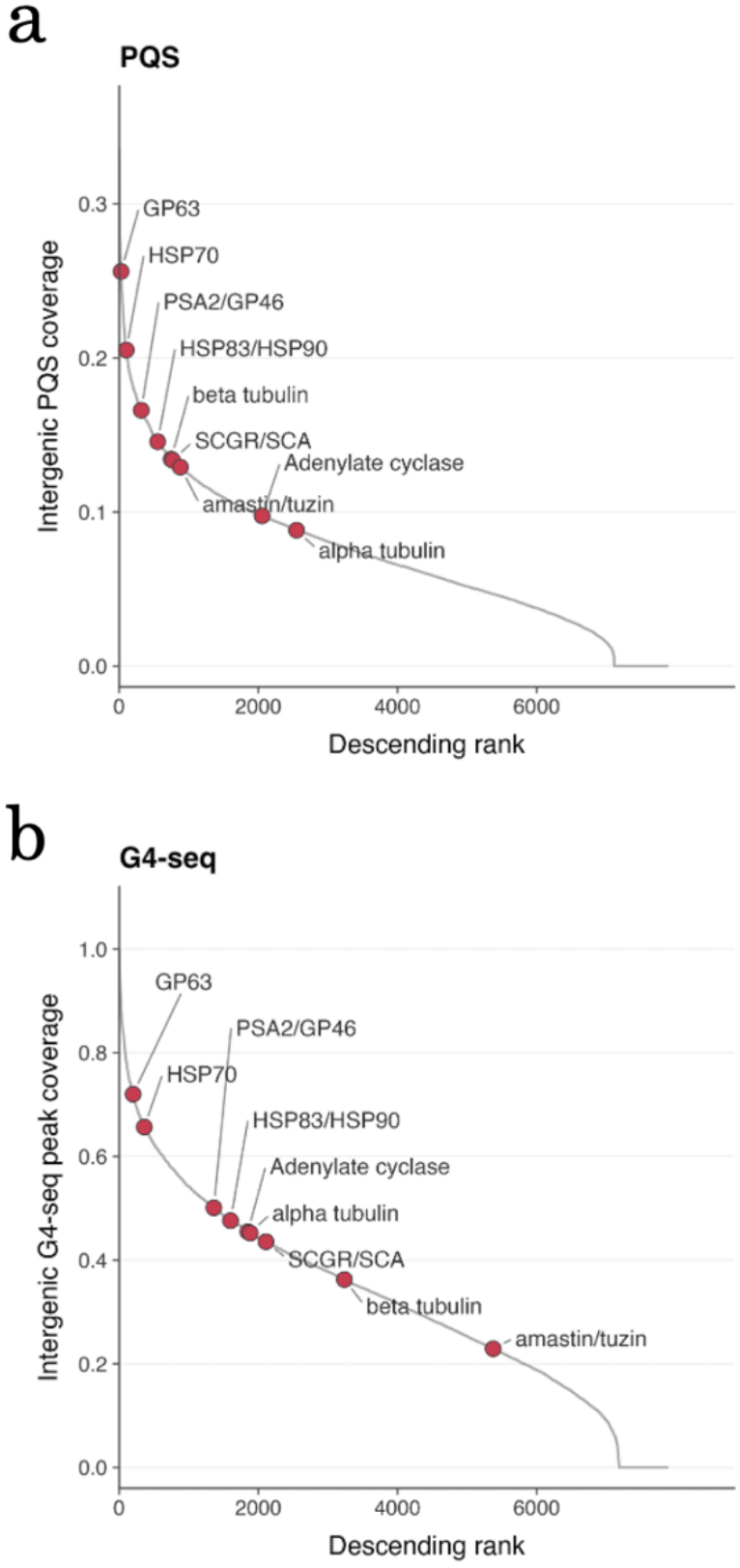
Predicted G-quadruplex-forming sequence (PQS) and G4-seq peak coverage at selected tandem gene loci. Gray curves show the genome-wide distributions of PQS coverage (a) and G4-seq peak coverage (b) across individual intergenic spacer (IGS) regions. Red points indicate locus-level coverage summaries for the nine selected tandem gene loci positioned according to their values relative to the distributions of individual IGSs.

For PQS coverage, the median upper-tail rank percentile of the nine selected loci was approximately 9.5%; six of the nine loci fell within the top 10% and seven fell within the top 25% of the plotted distribution. Six of the nine loci also fell within the top 25% of G4-seq peak coverage. An exploratory running enrichment score analysis yielded *P* = 6.0 × 10^−5^ for PQS coverage and *P* = 5.3 × 10^−3^ for G4-seq peak coverage. These statistics accompany the descriptive observation that the selected loci tend to occupy the high-coverage portion of the genome-wide IGS distribution.

Most of the selected TGA-associated intergenic regions exhibited a relatively high GC content, except for the adenylate cyclase-associated locus (Figure S1). Thus, local GC content may partly contribute to the elevated PQS and G4-seq coverage observed at these loci.

### G4-forming potential occurs within repeat-containing coding regions

In our previous study, we reported diverse TR architectures in kinetoplastid proteins, including repeat units showing patterns consistent with concerted evolution, with within-species homogenization and between-species divergence (13). To investigate associations between repeat evolution and G4s, we focused on three genes identified in that study that encode proteins containing relatively homogeneous TRs: Flam3 (*LmjF*.*16*.*1660*), Flam8 (*LmjF*.*33*.*3070*), and Faz1 (*LmjF*.*34*.*2530*). Their protein-coding regions were ranked by PQS coverage and G4-seq peak coverage relative to other protein-coding gene regions (Figure 5).

**Figure 5:**
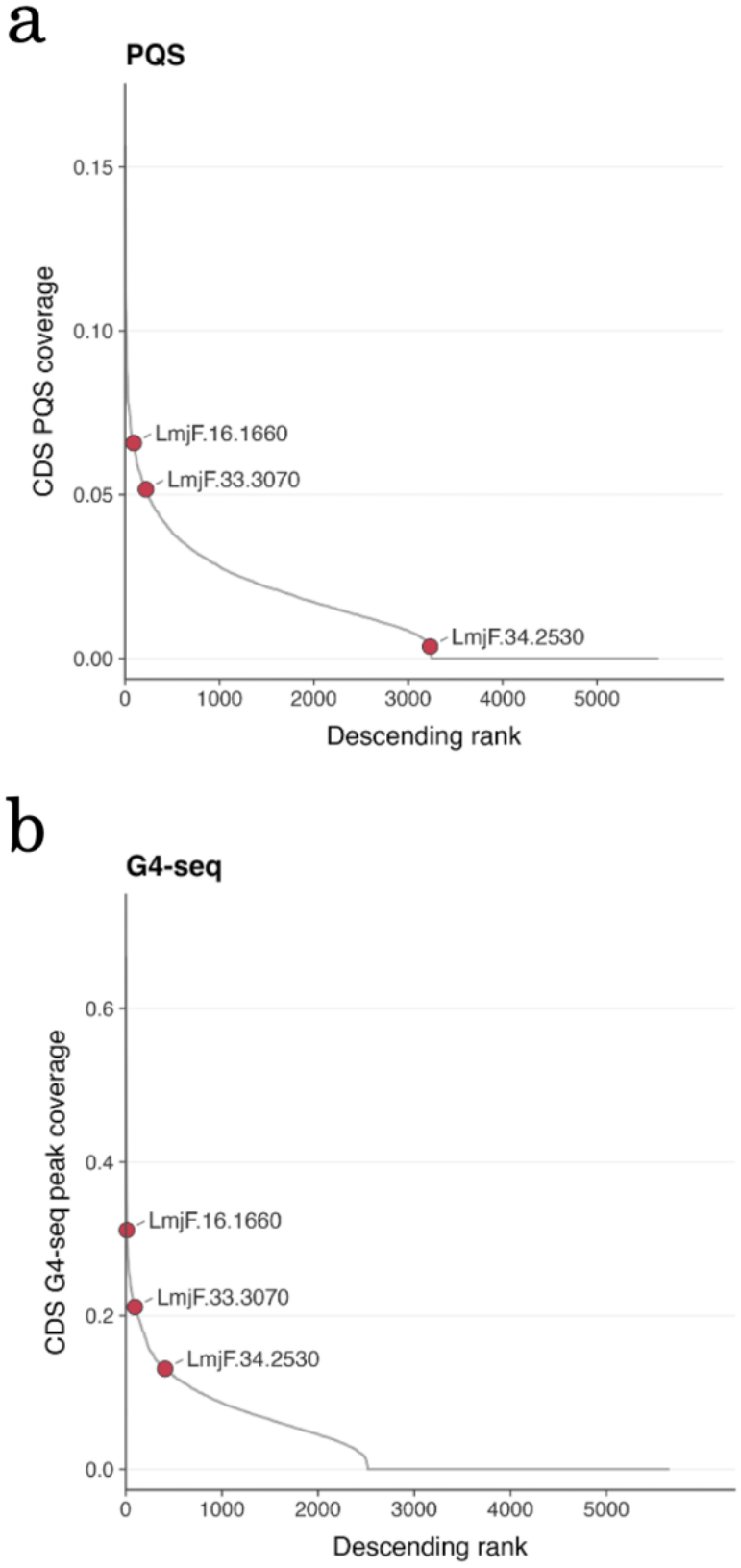
Predicted G-quadruplex-forming sequence (PQS) and G4-seq peak coverage in repeat-containing coding regions. Gray curves show the genome-wide distributions of PQS coverage (a) and G4-seq peak coverage (b) across the analyzed protein-coding regions. Red points indicate Flam3 (LmjF.16.1660), Flam8 (LmjF.33.3070), and Faz1 (LmjF.34.2530).

Flam3 and Flam8 showed elevated PQS coverage and ranked second and first, respectively, in absolute PQS counts among the analyzed genes. Faz1 contained comparatively few predicted PQSs but showed substantial G4-seq peak coverage. The two selected Flam3 sequences tested in the ThT assay also produced fluorescence responses consistent with their G4-forming potential (Figure 3).

Among the loci examined, Flam3 was particularly informative because its repeat units were readily identifiable and showed both amino acid polymorphisms shared across species and residues that were largely uniform among repeat copies within a species but differed between species. We therefore compared the amino acid repeat units from Flam3 homologs across nine *Leishmania* species (Figure S2) and examined codon-level variations in *L. major*. Shared amino acid variants coexisted with species-associated sequence backgrounds. Both arginine and glycine at position 24 were present in the sampled repeat sets of the six species. In *L. major*, 17 of the 28 repeat units carried arginine and 11 carried glycine at position 24, whereas asparagine at position 48 and glutamate at position 68 were shared by all 28 repeat units. At position 48, repeat units from the other sampled species instead carried aspartate or glycine. Thus, the R24 and G24 variants occurred on a common species-associated sequence background rather than defining two uniformly distinct classes of repeat units.

Codon-level comparisons revealed linked synonymous and non-synonymous variants. In *L. major*, the synonymous proline codons CCA and CCG at position 36 were associated with glutamate and arginine, respectively, at position 37, and both local sequence classes occurred on R24 and G24 backgrounds. Moreover, among the 27 units excluding the divergent terminal unit (unit 28), all four combinations of synonymous variants at codons 36 and 60 were present: CCA–GCA (7 units), CCA–GCG (4), CCG–GCA (14), and CCG–GCG (2).

These codons encode proline and alanine residues at positions 36 and 60, respectively. These observations document a mosaic distribution of variants among repeat units that is compatible with localized sequence exchange, with short-tract gene conversion representing a plausible mechanism. However, recurrent mutation and other recombination processes cannot be excluded from these sequence comparisons alone.

Flam8 was relatively GC-rich, whereas Flam3 did not show comparably elevated GC content despite its high PQS and G4-seq peak coverage (Figure S1). Together, these findings identify Flam3 as a candidate locus for investigating how G4-forming potential relates to repeat-unit sequence variation and repeat evolution.

### G4-forming potential occurs within homologous repeats associated with DNA amplification

Direct and inverted homologous repeats are widespread in *Leishmania* genomes (6). We selected the DHFR-TS and H loci (Figures 6 and S3) because direct repeats at DHFR-TS have been linked to circular amplification and inverted repeats at the H locus to linear amplification (6,7). Drug resistance-associated amplification and other copy-number changes provide additional genomic context (41). IGV views show the genomic organization of these loci and the positions of homologous repeats, PQSs, and available G4-seq signals (Figure 6), with enlarged views of the paired homologous repeat regions shown in Figure S3.

**Figure 6:**
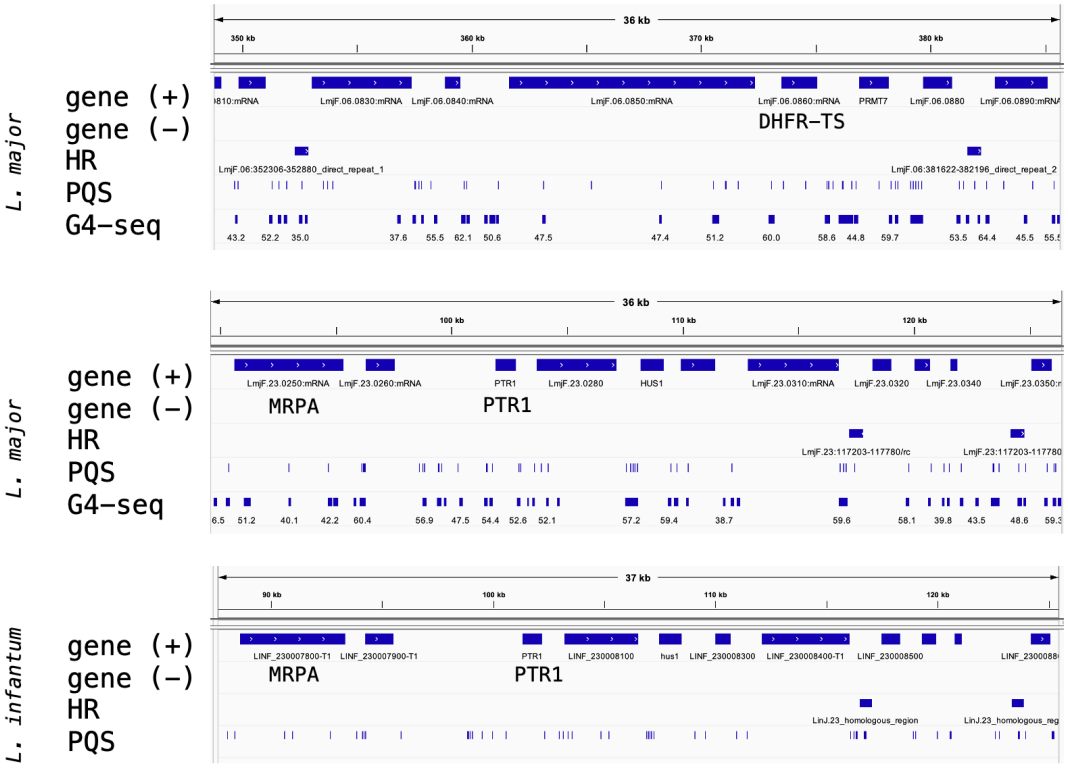
Genomic context of homologous repeats associated with DNA amplification. The top panel shows the DHFR-TS region of L. major. The middle and bottom panels show H-locus-associated regions containing MRPA and PTR1 in *L. major* and *L. infantum*, respectively. Tracks show gene annotations on each strand, homologous repeat intervals (HRs), predicted G-quadruplex-forming sequences (PQSs), and, for L. major, G4-seq peak intervals. Enlarged views of the repeat-associated intervals are provided in Figure S3.

Inspection of the enlarged views revealed that the same candidate of the PQS occurred near the center of both homologous repeats at the DHFR-TS locus. A G4-seq peak was located near this sequence in the left-hand repeat (Figure S3, top panels). In the H-locus-associated regions, PQSs were similarly located near the centers of the paired homologous repeats in both *L. major* and *L. infantum* (Figure S3, middle and bottom panels). In *L. major*, a G4-seq peak was observed near the PQS in the right-hand repeat.

Three selected PQSs from these amplification-associated repeats, one from the DHFR-TS locus in *L. major* and two from the H locus in *L. infantum*, were evaluated using the ThT fluorescence assay (Figure S4). All three produced higher fluorescence signals than the negative control, supporting their G4-forming potential under the assay conditions.

Together, these observations identified candidate G4-forming sequences within homologous repeats associated with circular or linear DNA amplification, with nearby G4-seq signals at some repeat copies and biochemical support from the selected sequences.

### RPA1 profiles show local enrichment near intergenic PQSs

To place the preceding observations in a cellular context, we examined the spatial relationship between intergenic PQSs and RPA1, an ssDNA-binding protein involved in the replication stress response, using published ChIP-seq data from *L. major* (30). This analysis considered PQSs in intervals between adjacent same-strand protein-coding genes without intervening annotated genes. RPA1 profiles showed a local elevation near the retained PQS intervals relative to their flanking regions, with particularly pronounced central-to-flank enrichment after 20 h of exposure to 0.5 mM hydroxyurea (HU) (Figure 7). Because each condition was normalized to its own mean flanking signal, these profiles describe local enrichment rather than absolute differences in RPA1 occupancy between treatments.

**Figure 7:**
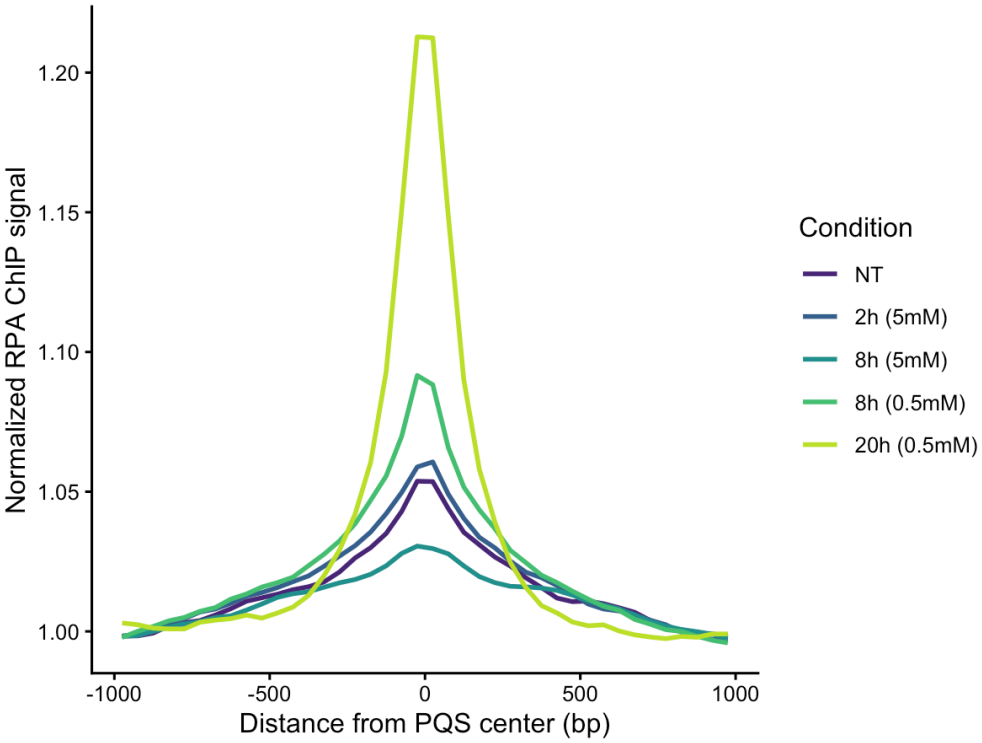
Local RPA1 enrichment around intergenic predicted G-quadruplex-forming sequences (PQSs) under different replication-stress conditions in *L. major*. Mean RPA1 ChIP-seq profiles are shown around the centers of retained intergenic PQS intervals in untreated cells (NT) and cells treated with hydroxyurea (HU) at 5 mM for 2 or 8 h, or at 0.5 mM for 8 or 20 h. Signals were summarized in 50-bp bins over ±1 kb. For each condition, a single normalization factor was calculated from the mean signal across the flanking intervals (−1,000 to −750 bp and +750 to +1,000 bp) across all retained PQSs. Each condition therefore has a mean flanking signal of 1; the profiles show local enrichment, not absolute differences in RPA1 occupancy between treatments.

Inspection of the RPA1 ChIP-seq tracks also revealed signals in genomic regions containing the DHFR-TS- and H-locus-associated homologous repeats (Figure S5). These locus views provide qualitative context, but the repetitive nature of the regions complicates quantitative interpretation of local RPA1 enrichment. We could not reliably assess the relationship between PQSs and RPA1 enrichment in the TGA and intragenic TR regions because genuine enrichment was difficult to distinguish from repeat-associated mapping artifacts. The original ChIP-seq study excluded designated high-copy regions from downstream analyses (30).

Local enrichment near intergenic PQSs was consistent with the presence of exposed ssDNA in their genomic neighborhoods. It does not directly detect G4 structures or establish whether G4 formation causes RPA1 recruitment.

## Discussion

### G4-forming potential across distinct repeat architectures

This study consolidates evidence for G4-forming potential at three scales of repetitive genomic organization in *Leishmania*: IGSs of selected TGAs, repeat-containing coding regions, and homologous repeats associated with DNA amplification. Previous studies established that trypanosomatid genomes contain numerous candidate G4-forming sequences that support G4-associated polymerase stalling *in vitro* (24,25). Our study relates these features to several repeat architectures with different evolutionary and functional contexts. The selected loci suggest a connection between structural potential and repeat organization, while leaving open how widespread this association is across all tandem arrays and whether it reflects a causal contribution of G4 formation to repeat turnover.

These approaches assess related but distinct properties. PQS prediction identifies sequence features recognized by a computational model, whereas G4-seq profiles report structure-associated polymerase stalling under the original *in vitro* conditions (25). ThT fluorescence supports the folding potential of selected oligonucleotides (33), although the dye can also respond to some non-G4 DNA structures (42). RPA1 ChIP-seq further revealed local enrichment of RPA1 signals around intergenic PQSs. Together, these complementary observations identified candidate loci for mechanistic investigation without directly establishing G4 formation or its functional consequences in parasite cells. Sequence composition can influence PQS predictions and G4-seq signals, whereas ambiguous mapping in repetitive regions can affect both sequencing assays.

At Faz1, G4-seq peaks covered a substantial fraction of the coding region despite the relatively small number of predicted PQSs (Figure 5). In the published *L. major* G4-seq dataset, pyridostatin increased the proportion of peaks associated with motifs compatible with two-tetrad or bulged G4s (25). Some sequences at Faz1 may likewise form noncanonical G4s under the assay conditions while falling below the pqsfinder prediction threshold. Other DNA structures, such as GC-rich hairpins, can also impede polymerase progression *in vitro* (43), although their contribution to the condition-dependent signal at Faz1 remains uncertain.

### Reciprocal relationships between G4 formation and repeat evolution

G4 formation offers a plausible connection between sequence architecture and DNA transactions. In yeast, the G4-forming capacity of the human CEB1 minisatellite contributes to instability when appropriate processing is impaired; this effect depends on the replication context (17,18). In human cells, loss of BLM increases recombination associated with G4 motifs, whereas a specific G4-forming sequence is required for pilin antigenic variation in *N. gonorrhoeae* (19,20). These studies provide mechanistic precedents, but do not establish that the same processes operate at the *Leishmania* loci examined here. In particular, a sequence that forms a structure *in vitro* may not remain folded long enough, or in the appropriate cellular context, to alter repair or replication.

The evolutionary relationship could operate in both directions. Duplication of an ancestral repeat can increase the abundance of a PQS without any effect of G4 formation during the duplication process. Conversely, if G4 influences replication or repair at a repetitive locus, it can modify the rate or spectrum of subsequent rearrangements. Such effects need not favor expansion; G4-associated minisatellite instability includes contractions and sequence loss as well as gains (17,18). A useful comparison for coding repeats is the yeast RNA polymerase II C-terminal domain, where repeat-length variation, G4-like structural potential, and DNA repair processes are linked to repeat-number maintenance (44). This example supports the consideration of a dynamic balance between gains and losses rather than progressive expansion driven by structural instability.

The Flam3 repeat-unit pattern is compatible with a history involving duplication and localized sequence homogenization; however, the interspersed amino acid variants do not uniquely identify gene conversion. Protein-level constraints and codon usage may also influence the underlying nucleotide architecture. Likewise, the occurrence of candidate G4-forming sequences within DHFR-TS- and H-locus-associated repeats places them in genomic contexts with established amplification histories (6,7,41), but does not identify the initiating lesion or demonstrate that the motif-containing segment controls amplification. These distinctions are important because repeat homogenization, copy-number change, and structural potential are different properties that can share a genomic location without a single common cause.

### GC-biased gene conversion (gBGC) may contribute to the sequence background of PQS enrichment

Recombination can also influence PQS distribution by changing nucleotide composition. gBGC favors G/C over A/T variants during gene conversion and can increase GC content over evolutionary time. In a comparative analysis of eukaryotic genomes, Pessia et al. found that chromosome length was negatively correlated with both total GC content and GC content at third codon positions (GC3) in *L. major*, a pattern consistent with that of gBGC (45). Because chromosome length was used as a proxy for recombination rate, these observations provide indirect support for the model rather than a direct measurement of conversion bias in this parasite.

A relevant gene-family precedent is Gp63. Mauricio et al. reported mosaic or fragmented gene conversion in Old World *Leishmania* Gp63 genes and proposed that their high GC3 may reflect biased gene conversion associated with greater opportunities for recombination in multicopy regions (10). This proposal is pertinent to the Gp63 array examined here, but its scope must be distinguished from our measurements; GC3 describes coding-sequence composition, whereas our TGA analysis concerns PQSs in adjacent IGSs. The earlier study, therefore, supports a possible evolutionary mechanism, not a direct explanation of intergenic PQS enrichment or evidence that gBGC operates at the specific sites analyzed here.

These findings suggest a reciprocal model in which DNA structure can affect replication or repair, whereas duplication, sequence exchange, and associated compositional changes influence the emergence and retention of G4-capable sequences. gBGC could contribute to this sequence background without selection for G4 formation. However, a higher GC content does not necessarily produce the arrangement of guanine tracts required for G4 folding, and sequence homogenization alone does not demonstrate a G/C transmission bias. Feedback between G4-associated DNA transactions and repeat propagation remains possible, but requires evidence that structural features change the balance of motif-containing repeat gains and losses. Neither gBGC nor the co-occurrence reported here establishes preferential propagation of G4-capable sequences.

### Replication stress and regulatory context

The RPA1 association provides a cellular context for this model. RPA binds exposed ssDNA; therefore, local enrichment near PQSs is compatible with replication- or repair-associated ssDNA in these regions. In *Caenorhabditis elegans*, unresolved G4-associated replication barriers can generate persistent nascent-strand gaps and alter subsequent repair outcomes (46), thus providing a mechanistic precedent for the connection between G4 formation and ssDNA. However, this mechanism was not observed at the *Leishmania* loci examined in this study. R-loops, transcription, replication initiation, and organization of polycistronic units provide other potential explanations for the local RPA1 pattern (28–31). Additionally, condition-specific normalization of the flanking signal prevented the present profiles from establishing an absolute increase in RPA1 occupancy under chronic HU exposure.

A connection between G4 formation and repeat turnover could affect gene dosage. Among *L. tropica* isolates, copy-number differences are strongly associated with transcript abundance, and repeat-mediated amplification in *Leishmania* can generate variants that become enriched under selection (4–6). If G4 formation affects the occurrence or processing of such rearrangements, its effects could extend to expression and phenotypic variation. This possibility separates the generation of variations from the subsequent selection of useful variants. Neither the presence of a PQS nor the amplification of a region containing one demonstrates selection for G4 formation itself.

Intergenic sequence enrichment also has plausible regulatory explanations. In polycistronic genomes, intervals between coding sequences can include untranslated regions and sequences relevant to RNA processing (3). At Hsp83, a thermosensitive polypyrimidine-rich element in the 3*′* UTR contributes to preferential translation (47). Transcript-resolved annotation of *L. donovani* also revealed enrichment of putative RNA G4-forming sequences in UTRs (32). These observations supported the consideration of RNA-level constraints alongside DNA-level recombination. DNA predictions, *in vitro* G4-seq profiles, and ThT measurements in this study do not establish RNA G4 formation or regulatory functions, and the overlap of our candidate motifs with experimentally defined regulatory elements remains unresolved.

### Future directions for testing the role of G4 formation in repeat evolution

The high PQS coverage observed at selected repetitive loci provides a starting point for testing the relationship between G4-forming sequences and repeat evolution. Establishing the biological significance of this association requires complementary comparative and experimental approaches to distinguish G4 formation from the consequences of duplication, sequence exchange, and local sequence composition.

Repetitive regions present particular challenges for both experimental investigation and sequencing-based analysis. Highly similar repeat copies can be difficult to distinguish or manipulate individually, and incomplete representation of repeat arrays and ambiguous read mapping can affect copy-number estimates and the interpretation of G4-seq and ChIP-seq signals. Consistent with these technical challenges, the original RPA1 study excluded designated high-copy regions from downstream analyses (30), underscoring the difficulty of reliably assessing RPA1 enrichment at repetitive loci. Consequently, the available data leave the relationship between PQSs and RPA1 within TGAs and intragenic repeats unresolved rather than providing evidence against such an association. Nevertheless, the local enrichment observed near intergenic PQSs provides a starting point for investigating this relationship through analyses that account for repeat organization and mappability, complemented by locus-specific experimental validation. Targeted long-read sequencing, validation of repeat organization and copy number, and locus-specific assays anchored in unique flanking sequences could help address these challenges. Combining these approaches with controlled reporter systems would facilitate mechanistic testing and subsequent evaluation in the native chromosomal context.

A key objective for future studies is to determine whether G4 formation increases recombination rates or alters recombination outcomes at repetitive loci. Comparisons of sequences with intact, disrupted, and restored G4-forming potential, accompanied by independent structural measurements, such as circular dichroism or UV melting, would provide a framework for testing causality. Such experiments should control for local sequence composition, homology between recombinant sequences, and repeat organization to distinguish the effects of G4 formation from those of the underlying sequence. Measuring recombination rates and characterizing gene conversion events and repeat copy-number changes would then help determine whether G4 formation influences repeat dynamics. Together, these experiments would connect the associations observed here to their biological consequences and clarify whether G4-capable sequences contribute to ongoing sequence and copy-number variation.

### Conclusion

Our analyses identified G4-forming potential in the IGSs of selected TGAs, repeat-containing coding regions, and homologous repeats associated with DNA amplification in *Leishmania*. PQS predictions, *in vitro* G4-seq profiles, and ThT assays of selected sequences provide complementary evidence for this potential, while RPA1 ChIP-seq revealed local enrichment near intergenic PQSs. Together, these findings support a reciprocal model in which G4 formation may influence recombination and repeat turnover, whereas duplication and sequence exchange reshape the distribution of G4-forming sequences. The identified loci provide a foundation for testing whether G4 formation alters recombination, gene conversion, and repeat copy-number dynamics, offering a framework for investigating how DNA secondary structures and repeat evolution interact to shape the genomic plasticity of *Leishmania*.

## Materials and Methods

### Datasets

Genome sequences and annotations were obtained from TriTrypDB (release 71) (48). Comparative PQS analyses included six *Leishmania* species (*L. major, L. donovani, L. infantum, L. amazonensis, L. braziliensis*, and *L. martiniquensis*) and three other kinetoplastids used for comparison: *T. brucei, T. cruzi*, and *C. fasciculata*. The strains used in this study are listed in Table S1.

Publicly available *in vitro* G4-seq data for *L. major* generated under K^+^ plus pyridostatin conditions were obtained from the NCBI Gene Expression Omnibus (accession GSE110582, sample GSM3003546) (25). RPA1 ChIP-seq signal tracks in bigWig format were provided by Black et al. (30).

### Prediction of PQSs

PQSs were predicted from the genome sequences using the pqsfinder R package with default parameters (49).

### ThT fluorescence assays

Ten initially selected PQSs and three additional candidates from the amplification-associated repeats were evaluated using ThT fluorescence assays (Figures 3 and S4). MCr (50), c-myc (33), oxy3.5 (33), and c-kit (51), which have been previously reported to form G4 structures, were used as positive controls, whereas non-G4-forming sequences ds26 (33) and RND1 (52) were used as negative controls. All sequences are listed in Table S2. The initial panel included two Flam3 sequences, five Hsp83/Hsp90-associated IGS sequences, one sequence between spliced-leader RNA genes, and two Hsp70-associated IGS sequences. Additional candidates comprised one DHFR-TS-associated sequence from *L. major* and two H-locus-associated sequences from *L. infantum*. Positive and negative control sequences were included, as shown in the figures. The oligonucleotides were synthesized using FASMAC (Atsugi, Japan) and purified using a reversed-phase cartridge before being dissolved in nuclease-free water. ThT was purchased from Millipore/Sigma-Aldrich (St. Louis, MO, USA). The oligonucleotides were diluted in folding buffer (100 mM KCl + 10 mM Tris-HCl, pH 7.4) to a concentration of 2 µM. The oligonucleotides were heated to 90 °C for 5 min and slowly cooled to room temperature over 2 h. The annealed oligonucleotides were transferred to 96-well black flat-bottom plates and mixed with 1 µM of ThT solution. Fluorescence emission was measured at 490 nm after excitation at 425 nm using a SpectraMax Paradigm Multi-Mode microplate reader (Molecular Devices, San Jose, CA, USA). ThT fluorescence was interpreted as supporting evidence for folding potential under the assay conditions rather than as direct evidence of G4 formation in parasite cells (33,42).

### Calculation of PQSs and G4-seq peak coverage

IGS regions were identified from the TriTrypDB (release 71) annotation of *L. major* using a custom Python script. Eligible IGSs were defined as positive-length intervals between adjacent annotated protein-coding genes located on the same strand. Intervals that overlapped with other annotated features were excluded. For each eligible IGS, PQS coverage and G4-seq peak coverage were calculated separately as the fraction of bases overlapped by the corresponding genomic intervals. All intervals overlapping an IGS by at least one base pair were included, and portions extending beyond the IGS boundaries were clipped to those boundaries. Overlapping intervals were merged when calculating the covered bases to avoid double counting, and features on either strand were included without strand matching.

Thus, coverage for an IGS *j* was defined as

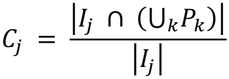

where *I*_*j*_ denotes the IGS interval and *P*_*k*_ denotes a PQS or G4-seq peak interval. IGSs without overlapping PQSs or peaks were assigned a coverage of zero.

IGSs associated with the nine selected TGAs were identified (Table S3). For each TGA, eligible IGSs were selected by matching their left-flanking gene identifiers to the corresponding gene list, excluding the final listed gene to avoid including the interval extending beyond the array. Coverage is summarized as the unweighted arithmetic mean across the retained IGSs within each TGA. This provided one representative value per locus, rather than treating potentially homologous and non-independent IGSs within an array as separate observations. The background consisted of eligible IGSs whose left-flanking genes were absent from all target gene lists.

Nine TGA-level means were pooled with the individual background IGS coverage values and ranked in descending order. For each TGA, the upper-tail rank percentage was calculated as 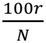, where *r* is the descending rank and *N* is the total number of values in the pooled dataset. Tied values were assigned the minimum rank within the tied group.

To assess whether the selected TGAs collectively occurred toward the high-coverage end of the ranked distribution, we calculated a one-sided, unweighted running-sum enrichment score. At ranked position k, the running sum was defined as

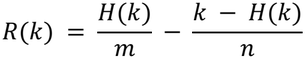

where *H*(*k*) is the number of TGA-level values in the first *k* positions, m is the number of selected TGAs, and n is the number of background IGSs. The enrichment score was the maximum nonnegative value of *R*(*k*). To avoid dependence on the ordering of tied coverage values, the score was evaluated at the ends of the tied-value groups.

An empirical null distribution was generated using 100,000 random label permutations. In each permutation, m positions were sampled without replacement from the pooled ranked dataset and designated as the target set, whereas the remaining positions formed the background. The one-sided empirical P-value was calculated as

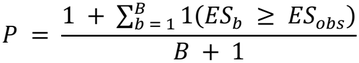

where *B* = 100,000, *ES*_obs_ is the observed enrichment score, and *ES*_*b*_ is the score from permutation b. Analyses were performed separately for PQS and G4-seq peak coverage. The permutation null treated TGA-level mean coverage values and individual background IGS coverage values as exchangeable observations under a working approximation. Although these values represent different sampling units, IGSs within each TGA share high sequence similarity and were expected to exhibit broadly similar coverage values, supporting the use of their mean as a representative value for the locus.

PQS coverage and G4-seq peak coverage were calculated separately for each annotated protein-coding gene region using the same interval overlap approach described above for IGSs. Coverage was defined as the fraction of bases within each gene region overlapped by the union of PQS or G4-seq peak intervals, with overlapping bases counted only once. Protein-coding gene regions of 1,000 bp or less were excluded from the analysis. The remaining regions were ranked in descending order of coverage, separately for PQSs and G4-seq peaks. The resulting rank-coverage distributions were visualized with Flam3 (*LmjF*.*16*.*1660*), Flam8 (*LmjF*.*33*.*3070*), and Faz1 (*LmjF*.*34*.*2530*) highlighted to show their positions relative to those of other protein-coding genes (Figure 5).

### Identification and alignment of Flam3 repeat units

For comparative analysis of Flam3 repeat units, we examined protein sequences from the six *Leishmania* species listed above and three additional species: *L. enriettii, L. guyanensis*, and *L. mexicana* (Table S1). Putative Flam3 homologs were identified by searching these protein sequence datasets using MMseqs2 (53) with the *L. major* Flam3 protein sequence as the query. Repeat-containing regions of the identified homologs were segmented into individual repeat units using a representative *L. major* Flam3 repeat-unit sequence as a reference. The amino acid sequences of the extracted repeat units were aligned using MAFFT (54).

### Analysis of RPA1 ChIP-seq enrichment around intergenic PQSs

Input-normalized RPA1 ChIP-seq bigWig tracks from *L. major* were obtained directly from Black et al. (2026). The datasets comprised untreated cells, cells exposed to 5 mM HU for 2 or 8 h, and cells exposed to 0.5 mM HU for 8 or 20 h.

Intergenic regions were defined as intervals between adjacent annotated protein-coding genes located on the same strand. Intervals containing intervening annotated genes, including noncoding RNA genes, were excluded. PQS intervals were intersected with the selected intergenic regions and clipped to the corresponding intergenic boundaries where necessary. The midpoint of each retained interval was used as the reference position for signal profiling. A 2-kb window extending 1 kb upstream and downstream of each reference position was divided into 40 non-overlapping 50-bp bins. Signal values were retrieved from the bigWig tracks using a custom Python script, and the arithmetic mean signal was calculated for each bin.

To compare local enrichment across treatment conditions, we used a single pooled normalization factor for each condition to place all PQS intervals on a common scale while retaining differences in signal intensity among intervals. This factor was calculated as the arithmetic mean of the signal values in all flanking bins from −1,000 to −750 bp and from +750 to +1,000 bp relative to the PQS centers, pooled across all retained PQS intervals. Within each condition, the signal in every bin of every PQS-centered window was divided by this same factor. The normalized profiles were then averaged at corresponding bin positions, with equal weight assigned to each PQS interval. Individual intervals were therefore not normalized to their own flanking means, and intervals with higher signal intensities could contribute more to the magnitude of the mean profile despite receiving equal averaging weights. This procedure set the mean flanking signal of the aggregate profile to 1 for each condition, while preserving differences in signal magnitude among intervals and the shape of the aggregate profile. Accordingly, the resulting profiles represent aggregate local enrichment relative to a shared, condition-specific flanking baseline rather than absolute RPA1 occupancy.

## Acknowledgements

We thank Dr. Jennifer A. Black for generously sharing the ChIP-seq data and for her valuable advice and insightful discussions concerning RPA1 analysis. We are also grateful to Dr. Frédéric Bringaud for insightful discussions and valuable suggestions. This paper was typeset with the bioRxiv word template by @Chrelli: www.github.com/chrelli/bioRxiv-word-template.

This study was supported by the Japan Society for the Promotion of Science (grant number 26K15061 to Hirotaka Matsumoto and 25K18791 to Jing Hong). This study was also supported by the Japan Agency for Medical Research and Development (AMED) under grant number JP256f0137009.

## Author contributions

J.H. and H.M. conceived the study and wrote the manuscript. H.M. performed the bioinformatic analyses, and J.H. conducted the experiments. T.S., K.K., and D.K.I. provided scientific advice and reviewed the manuscript.

---

**Figure S1:**
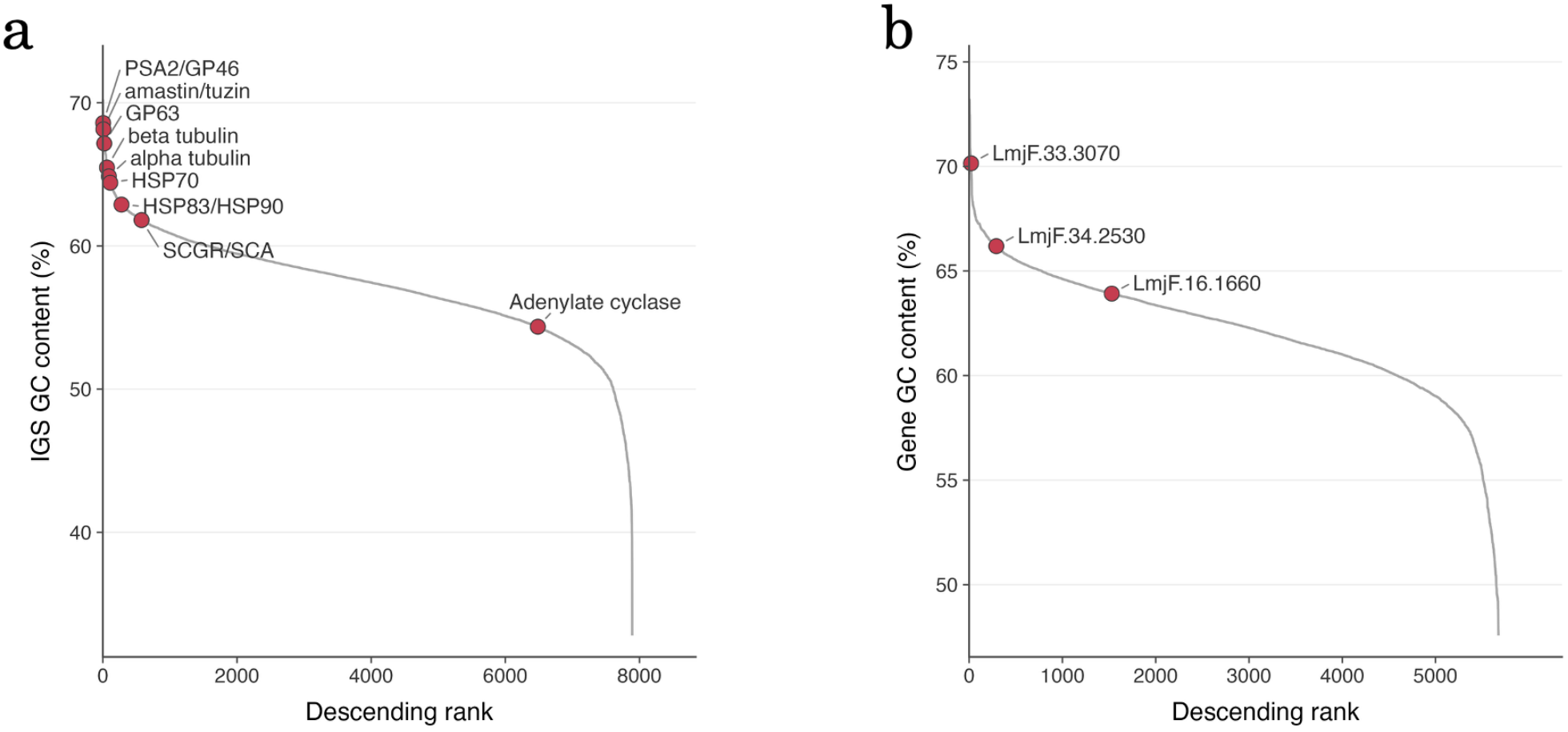
GC content of selected tandem gene loci and repeat-containing coding genes. The left panel shows locus-level GC-content summaries for the selected TGA-associated intergenic regions relative to the genome-wide distribution of individual IGS GC-content values. The right panel shows the GC content of Flam3 (LmjF.16.1660), Flam8 (LmjF.33.3070), and Faz1 (LmjF.34.2530) relative to that of other analyzed protein-coding regions. Gray curves represent the background distributions, and red points indicate the selected loci or genes.

**Figure S2:**
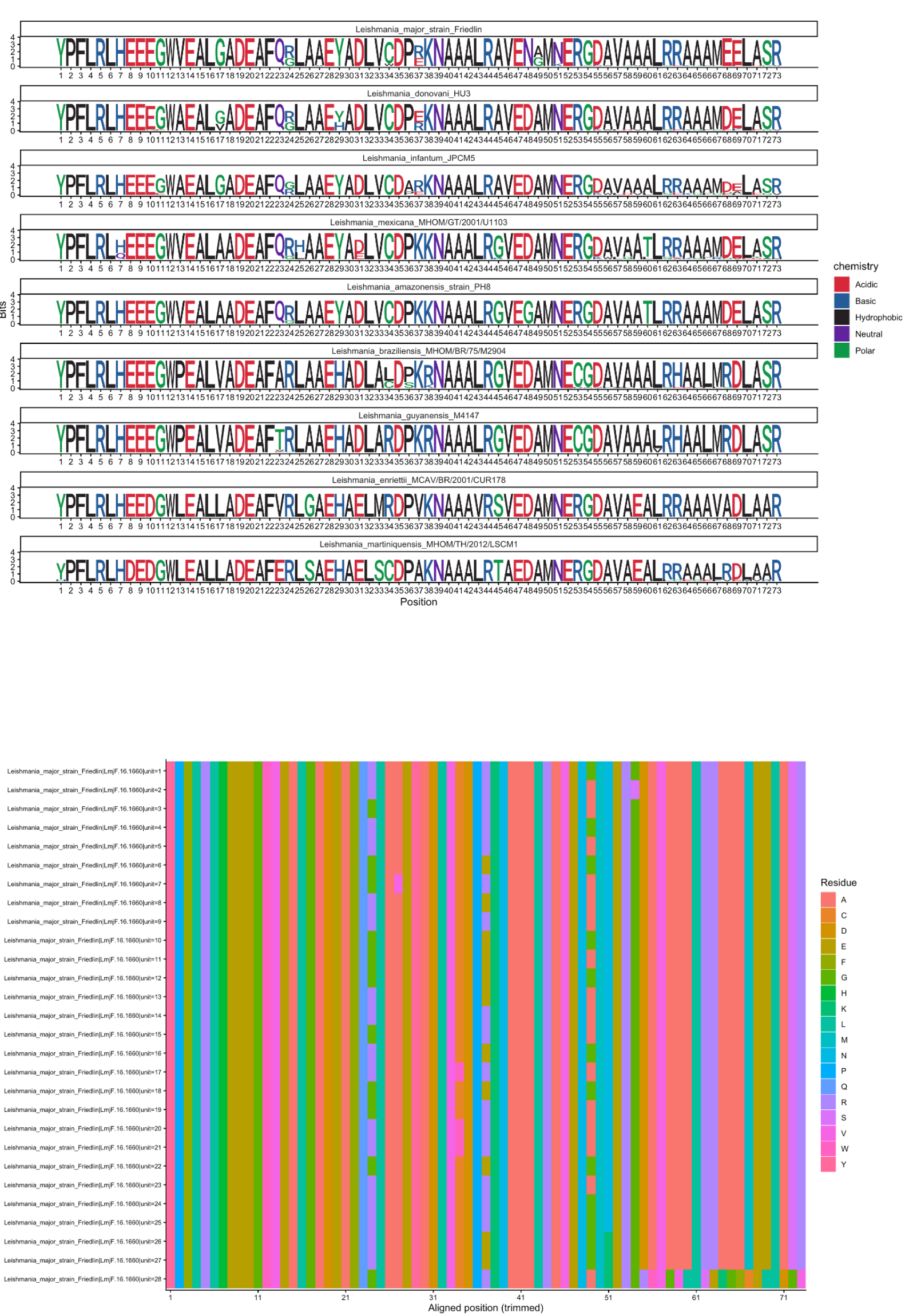
Amino acid variation among Flam3 tandem repeat units in *Leishmania* species. The upper panel shows amino acid sequence logos for Flam3 repeat units from the indicated species. The lower panel shows the amino acid sequences of individual *L. major* repeat units in their order from the N-terminus to the C-terminus, with residues indicated by the color key.

**Figure S3:**
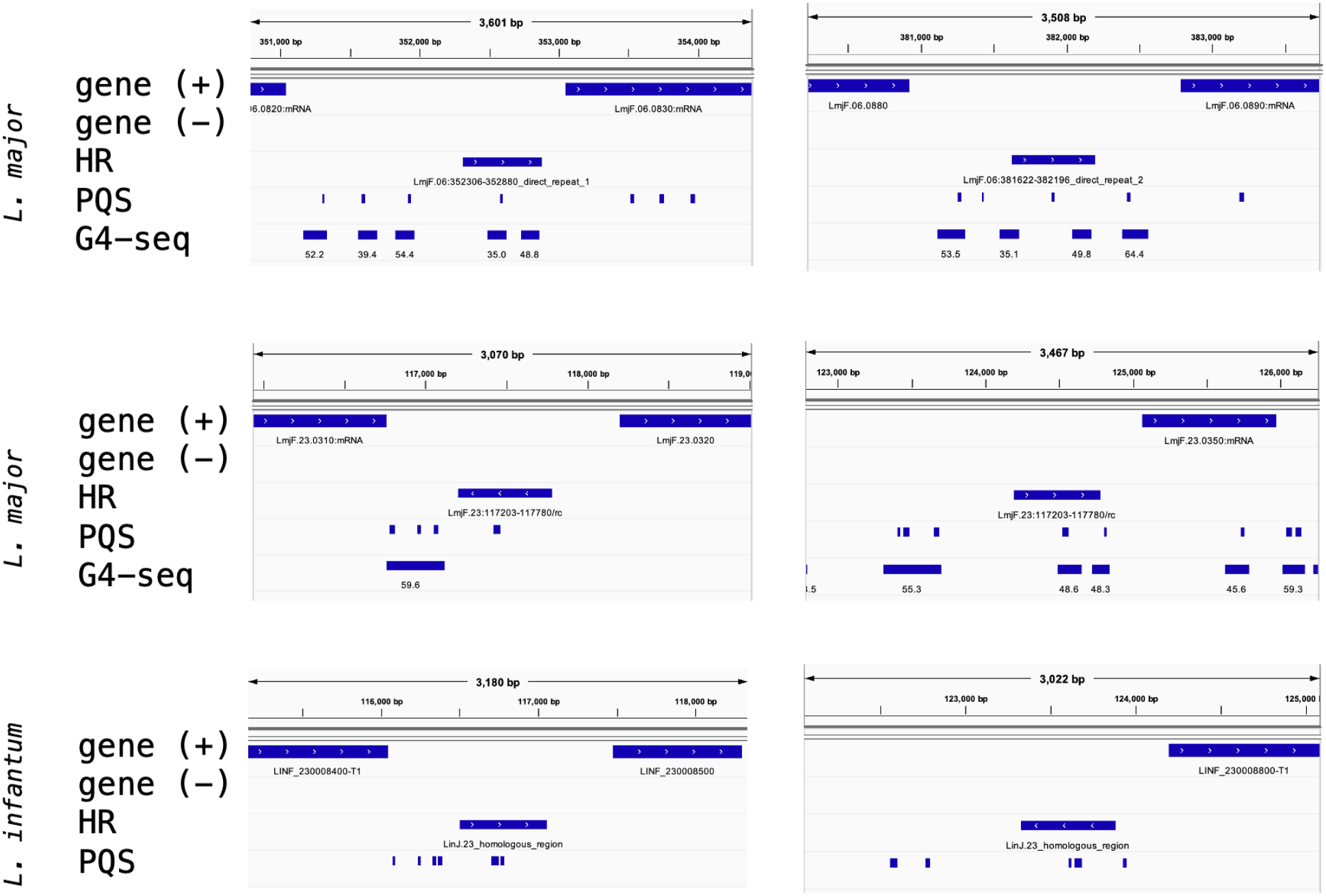
Enlarged IGV views of homologous repeats associated with DNA amplification. The top row shows the paired DHFR-TS-associated repeats in *L. major*. The middle and bottom rows show paired H-locus-associated repeats in *L. major* and *L. infantum*, respectively. Left and right columns correspond to repeats on the left and right sides of each locus, not to strand orientation. Tracks show gene annotations on the positive and negative strands, homologous repeat intervals (HRs), PQSs, and, for *L. major*, G4-seq peak intervals. The broader genomic contexts are shown in Figure 6.

**Figure S4:**
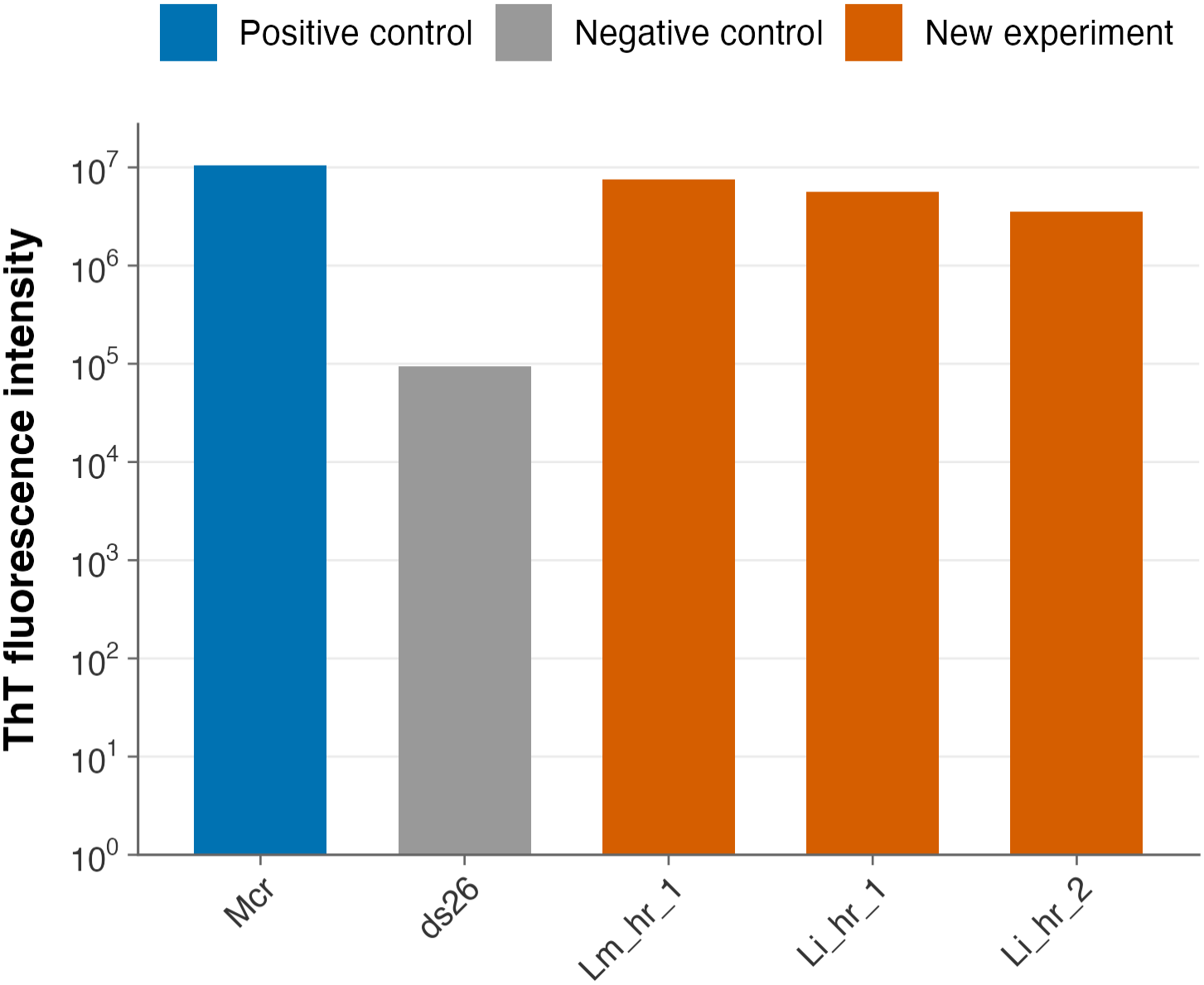
ThT fluorescence responses of candidates from amplification-associated homologous repeats. Bars show the positive control (Mcr), the negative control (ds26), one DHFR-TS-associated candidate from *L. major* (Lm_hr_1), and two H-locus-associated candidates from *L. infantum* (Li_hr_1 and Li_hr_2), in that order. Fluorescence is displayed on a logarithmic axis and provides supporting evidence for folding under the assay conditions. The ThT assays were performed using the same experimental approach as in Figure 3 but in a separate experimental run. Therefore, the fluorescence values cannot be directly compared between the two experiments. Oligonucleotide sequences are listed in Table S2.

**Figure S5:**
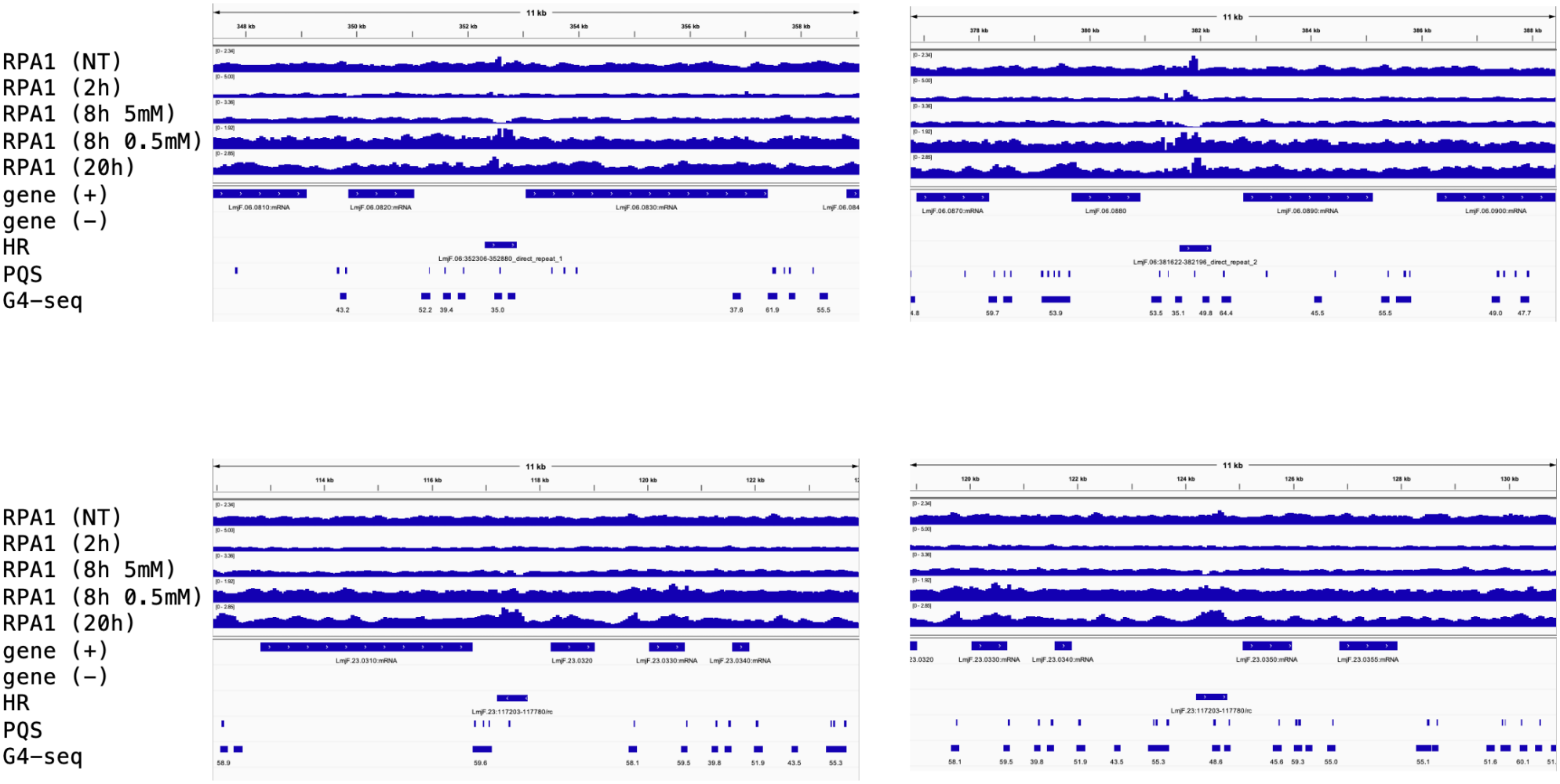
RPA1 ChIP-seq tracks around amplification-associated homologous repeats in *L. major*. The top row shows the DHFR-TS-associated regions, and the bottom row shows the H-locus-associated regions. Left and right columns correspond to the homologous repeats on the left and right sides of each locus. Tracks show RPA1 signals for untreated cells (NT) and cells treated with 5 mM HU for 2 or 8 h, or 0.5 mM HU for 8 or 20 h, followed by gene annotations, homologous repeat intervals (HRs), PQSs, and G4-seq peak intervals.

**Table S1.** Species and strains used in the genomic analyses.

| **Species** | **Strain/Isolate** |
|---|---|
| *L. major* | Friedlin |
| *L. donovani* | HU3 |
| *L. infantum* | JPCM5 |
| *L. amazonensis* | PH8 |
| *L. braziliensis* | MHOMBR75M2904 |
| *L. martiniquensis* | MHOMTH2012LSCM1 |
| *L. enriettii* | MCAVBR2001CUR178 |
| *L. guyanensis* | M4147 |
| *L. mexicana* | MHOMGT2001U1103 |
| *T. brucei* | Lister427_2018 |
| *T. cruzi* | YC6 |
| *C. fasciculata* | CfCl |

**Table S2.**
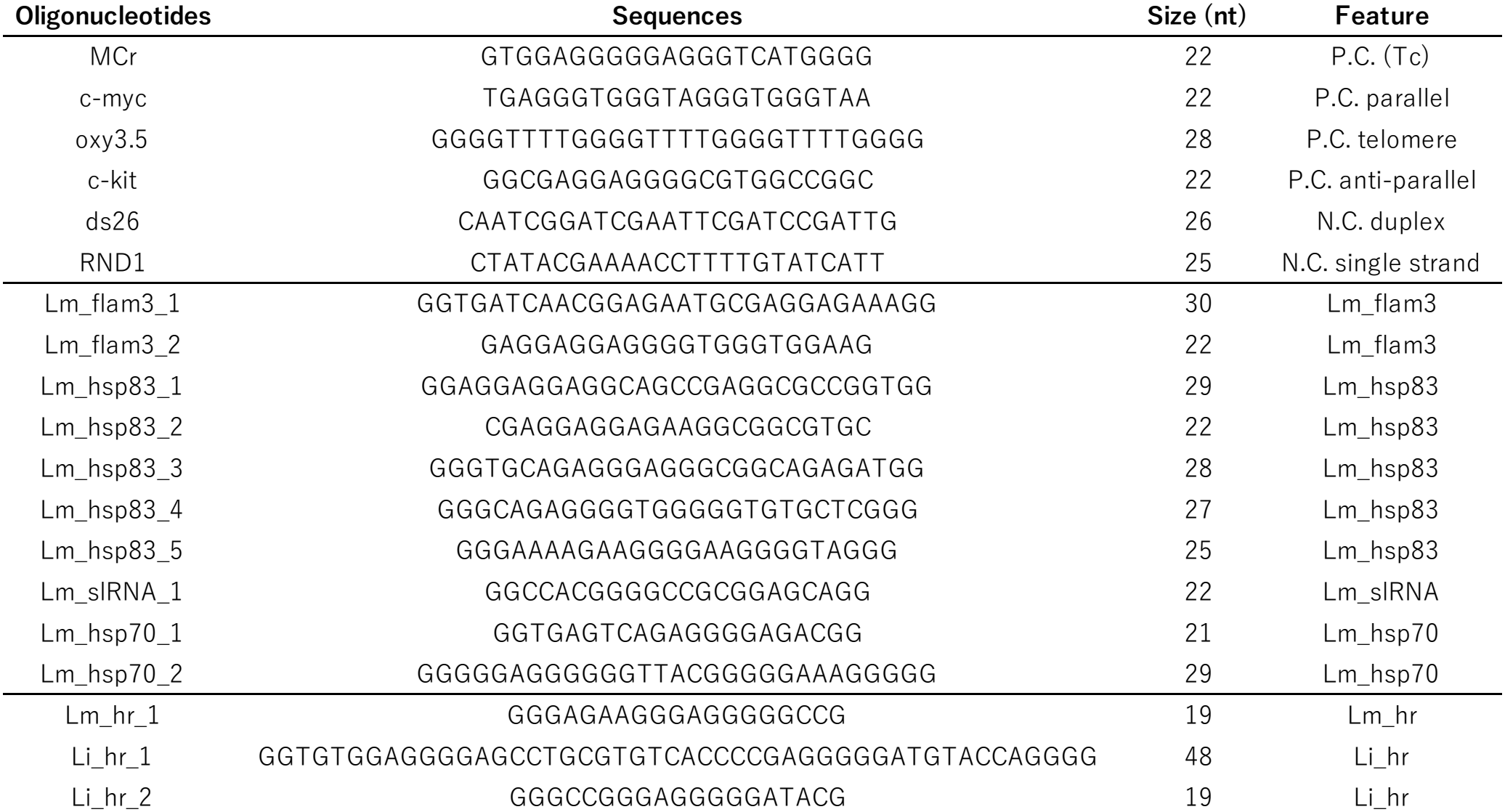
Oligonucleotides used in the thioflavin T fluorescence assays.

**Table S3.** Repetitive gene loci associated with gene conversion, concerted evolution, or gene duplication in *Leishmania major* Friedlin.

| **gene family / locus** | **Gene ID (left)** | **Gene ID (right)** | **Evolutionary feature** |
|---|---|---|---|
| SCGR/SCA gene cluster | LmjF.02.0160 | LmjF.02.0230 | Extensive gene conversion among SCGR subfamily genes |
| Putative adenylate cyclase-like gene cluster<sup>1</sup> | LmjF.09.0320 | LmjF.09.0340 | Putative recurrent gene conversion inferred from phylogenetic incongruence |
| GP63 (leishmanolysin) | LmjF.10.0460 | LmjF.10.0480 | Mosaic gene conversion; sequence homogenization and diversification |
| PSA (GP46) gene cluster<sup>2</sup> | LmjF.12.0860 | LmjF.12.1090 | Segmental duplication, intragenic and intergenic recombination |
| α-tubulin gene array | LmjF.13.0280 | LmjF.13.0390 | Tandem gene amplification; highly conserved coding sequences |
| HSP70 gene cluster | LmjF.28.2770 | LmjF.28.2780 | Tandem gene duplication; conserved coding sequences and divergent 3' UTRs; copy-number variation |
| HSP83 (HSP90) gene array<sup>3</sup> | LmjF.33.0312 | LmjF.33.0365 | High-copy tandem amplification; highly similar gene copies; assembly-dependent copy-number variation |
| β-tubulin gene array | LmjF.33.0792 | LmjF.33.0820 | Concerted evolution of coding sequences; divergence of noncoding regions; possible ectopic gene conversion |
| δ-Amastin/tuzin-rich gene cluster<sup>4</sup> | LmjF.34.1560 | LmjF.34.1980 | Tandem gene expansion and recombination-driven diversification |

<sup>1</sup> These genes are annotated as hypothetical proteins in the genome annotation used in this study, but were classified as putative adenylate cyclase-like proteins based on sequence homology by Rogozin et al. (2020).
<sup>2</sup> The analyzed interval contains PSA family genes as well as intervening genes belonging to other families. In addition, in the genome annotation version used in this study, the numerical order of gene IDs within this locus does not always correspond to their physical order along the chromosome.
<sup>3</sup> HSP83 is the Leishmania homolog of HSP90. The reported gene copy number differs between genome assemblies.
<sup>4</sup> The interval encompasses a δ-amastin-rich region with associated tuzin genes. Functional annotations vary among genome versions, and the interval may include genes outside these two families.

